# Targeting IGF2BP1 reverses tumor-intrinsic immune evasion in pancreatic ductal adenocarcinoma

**DOI:** 10.64898/2026.12.20.775538

**Authors:** Nadine Bley, Alexander Rausch, Robin Benedikt Rolnik, Julia Urbainski, Bruno Grießler, Markus Glaß, Theresa Simon, Sunita Tripathee, Mohammed Dipto, Lara Meret Peters, Hend Elrewany, Khursheed Ul Islam Mir, Nico Hesselbarth, Jonas Rosendahl, Ehab Ghazy, Wolfgang Sippl, Stefan Hüttelmaier

**Affiliations:** Institute of Molecular Medicine, Section for Molecular Cell Biology, Faculty of Medicine, Martin Luther University Halle-Wittenberg, 06120 Halle, Germany; Department of Medicinal Chemistry, Institute of Pharmacy, Martin Luther University Halle-Wittenberg, 06120 Halle, Germany; Department of Internal Medicine IV, Hematology and Oncology, Martin Luther University Halle-Wittenberg, Halle, Germany; Department of Internal Medicine I, Gastroenterology and Pneumology, Martin Luther University Halle-Wittenberg, Halle, Germany

**Keywords:** IGF2BP1, spatial CTL subtype, organoid co-culture, immune evasion, RNA-binding proteins

## Abstract

Pancreatic ductal adenocarcinoma (PDAC) is largely refractory to T cell-directed immunotherapy, yet tumor-cell-intrinsic mechanisms of resistance remain incompletely understood. Here, we identify the oncofetal RNA-binding protein IGF2BP1 as a context-dependent regulator of immune resistance in PDAC. Across patient datasets, IGF2BP1 expression was enhanced and associated with adverse outcomes predominantly in cytotoxic T lymphocyte (CTL)-enriched tumors. Single-cell analyses localized IGF2BP1 mainly to malignant ductal cells and linked its expression to attenuated interferon-response programs. Mechanistically, IGF2BP1 depletion reduced MDM2, increased IRF1 and MHC-I expression, and simultaneously decreased PD-L1, thereby uncoupling antigen presentation from inhibitory checkpoint expression. Genetic depletion or pharmacological inhibition of IGF2BP1 enhanced immune-mediated killing across distinct human PDAC models. In KPC-derived organoid co-cultures, combining IGF2BP1 inhibition with autologous, tumor-primed splenocytes converted partial growth inhibition into net organoid regression. Multiplex imaging of human PDAC revealed heterogeneous CTL-desert, CTL-excluded and CTL-inflamed phenotypes, with stromal architecture not uniformly predicting CTL localization. IGF2BP1 expression was highest in CTL-excluded tumors. Spatial cross-K analysis revealed local spatial segregation of CTLs and non-CTL T cells from IGF2BP1-positive malignant cells, contrasting with the preferential association of CTLs with IGF2BP1-negative cells. Together, these findings identify IGF2BP1 as a tumor-cell-intrinsic regulator of immune resistance that limits susceptibility to immune-mediated killing even in T-cell-containing tumors, supporting its therapeutic targeting to complement antitumor immune responses.

## Introduction

Pancreatic ductal adenocarcinoma (PDAC) remains one of the most lethal malignancies, with limited therapeutic options and profound resistance to immunotherapy. Despite the transformative clinical activity of immune checkpoint blockade in several solid tumors, responses in PDAC are largely confined to the small subset of tumors with mismatch-repair deficiency or microsatellite instability^1^. This resistance has commonly been attributed to the low mutational burden of PDAC, limited availability of immunogenic neoantigens, and a highly immunosuppressive tumor microenvironment characterized by abundant stromal components and dysfunctional or spatially restricted T-cell infiltrates^2–6^. Yet, increasing evidence indicates that antitumor immunity is not determined by antigenicity alone. Productive activation of T cells within tumors can initiate potent local tumoricidal responses even independently of direct tumor-antigen recognition, through cytokine-driven and innate effector mechanisms involving IFN-γ, TNF and nitric oxide^7^. Thus, the capacity of tumor cells to sense, amplify or evade locally generated immune signals may represent an important determinant of therapeutic susceptibility, particularly in tumors with limited intrinsic immunogenicity such as PDAC.

A central component of this interaction is the interferon response. IFN signaling coordinates antigen processing and presentation, promotes MHC class I expression and thereby facilitates recognition of malignant cells by cytotoxic T lymphocytes (CTLs). At the same time, interferon signaling induces adaptive immune checkpoints, most prominently PD-L1, allowing tumor cells to counterbalance increased immune recognition. The resulting phenotype therefore reflects not simply the magnitude of IFN signaling but the relative engagement of immune-stimulatory and immune-inhibitory outputs. Tumor-cell-intrinsic mechanisms that shift this balance may permit malignant cells to persist even within immune-cell-rich environments^8^. Such mechanisms could be particularly relevant in PDAC, where the mere presence of T cells does not necessarily imply effective tumor-cell access or cytotoxic activity^1^.

Post-transcriptional gene regulation by RNA-binding proteins (RBPs) provides a rapid means of coordinating cellular adaptation to environmental signals. RBPs control transcript stability, localization and translation and are increasingly recognized as regulators of oncogenic signaling, cellular plasticity and stress responses^9^. Among them, the oncofetal RBP insulin-like growth factor 2 mRNA-binding protein 1 (IGF2BP1) is largely silenced in adult tissues but re-expressed in numerous malignancies, where it promotes tumor-cell survival, proliferation, invasion and therapy resistance through stabilization and translational control of oncogenic transcripts^10–12^. Pharmacological disruption of IGF2BP1–RNA interactions by the small-molecule inhibitor BTYNB impairs tumor-cell growth across solid and hematological cancer models, supporting the therapeutic potential of IGF2BP1 targeting ^10,12–15^. Recent evidence indicates that these oncogenic functions extend to tumor–immune interactions. We previously identified IGF2BP1 as a tumor-cell-intrinsic regulator of interferon responses that uncouples MHC-I from PD-L1 expression and thereby limits T-cell-mediated tumor control in ovarian cancer^16^. Consistent with a broader immunoregulatory function, IGF2BP1 has been linked to impaired interferon responses and resistance to immunotherapy in melanoma^17^, while pharmacological targeting of IGF2BP1 reduced PD-L1 expression and enhanced immune-cell recruitment in hepatocellular carcinoma^18^. Together, these observations identify IGF2BP1 as a potential molecular interface between oncogenic RNA regulation and tumor immune escape.

Whether and in which immunological contexts this function becomes relevant in PDAC is unknown. This question is particularly important because immune resistance in PDAC cannot be reduced to either limited T-cell abundance or a single structural barrier. Although desmoplastic stroma can restrict immune-cell trafficking, CTL-poor tumors are not invariably characterized by extensive or compact stroma, while substantial T-cell populations can accumulate within stromal compartments without gaining effective access to malignant cells^1^. Consequently, stromal abundance, stromal organization and T-cell localization represent related but non-equivalent dimensions of immune resistance. Tumor-cell-intrinsic mechanisms that enable malignant cells to withstand or spatially evade an existing T-cell response could therefore be particularly relevant in CTL-containing PDAC and may expose therapeutic vulnerabilities that are not apparent from overall immune-cell abundance alone.

Here, we show that IGF2BP1 defines a tumor-cell-intrinsic immune resistance mechanism in PDAC whose relevance depends on the immunological context of the tumor. Integrating patient survival and single-cell transcriptomics with genetic and pharmacological perturbation, immune-competent co-culture models and spatial profiling of human PDAC, we demonstrate that IGF2BP1 shifts interferon signaling away from effective tumor-cell recognition and limits T-cell-mediated killing. Its adverse prognostic association specifically in CTL-enriched tumors led us to examine IGF2BP1 within the spatial immune architecture of human PDAC, revealing that stromal organization alone does not account for T-cell accessibility and that IGF2BP1-positive tumor cells are spatially less associated with T cells. Thus, IGF2BP1 links oncogenic post-transcriptional regulation to both functional and spatial immune resistance, identifying RBP targeting as a potential strategy to increase T-cell susceptibility in otherwise immunologically inaccessible PDAC.

## Results

### The prognostic association of IGF2BP1 depends on the CTL context of PDAC

We previously identified IGF2BP1 as a tumor-cell-intrinsic regulator of immune evasion in ovarian cancer, where high IGF2BP1 expression was associated with reduced CTL activity and impaired interferon responses (Fig. 1A). To determine whether this relationship extends to other cancer entities, we analyzed the association of IGF2BP1 expression with CTL abundance and interferon-response scores across TCGA carcinoma cohorts. The relationship varied substantially between tumor types (Fig. 1B). HNSC and STAD showed patterns similar to ovarian cancer, with IGF2BP1 expression negatively associated with CTL and interferon-response scores. In contrast, PDAC showed a strikingly different pattern, with IGF2BP1 expression strongly and positively associated with both CTL abundance and interferon-response activity. This unexpected association suggested that, rather than marking immune-poor tumors, IGF2BP1 may become particularly relevant in PDAC tumors in which an immune response is already present.

**Figure 1.**
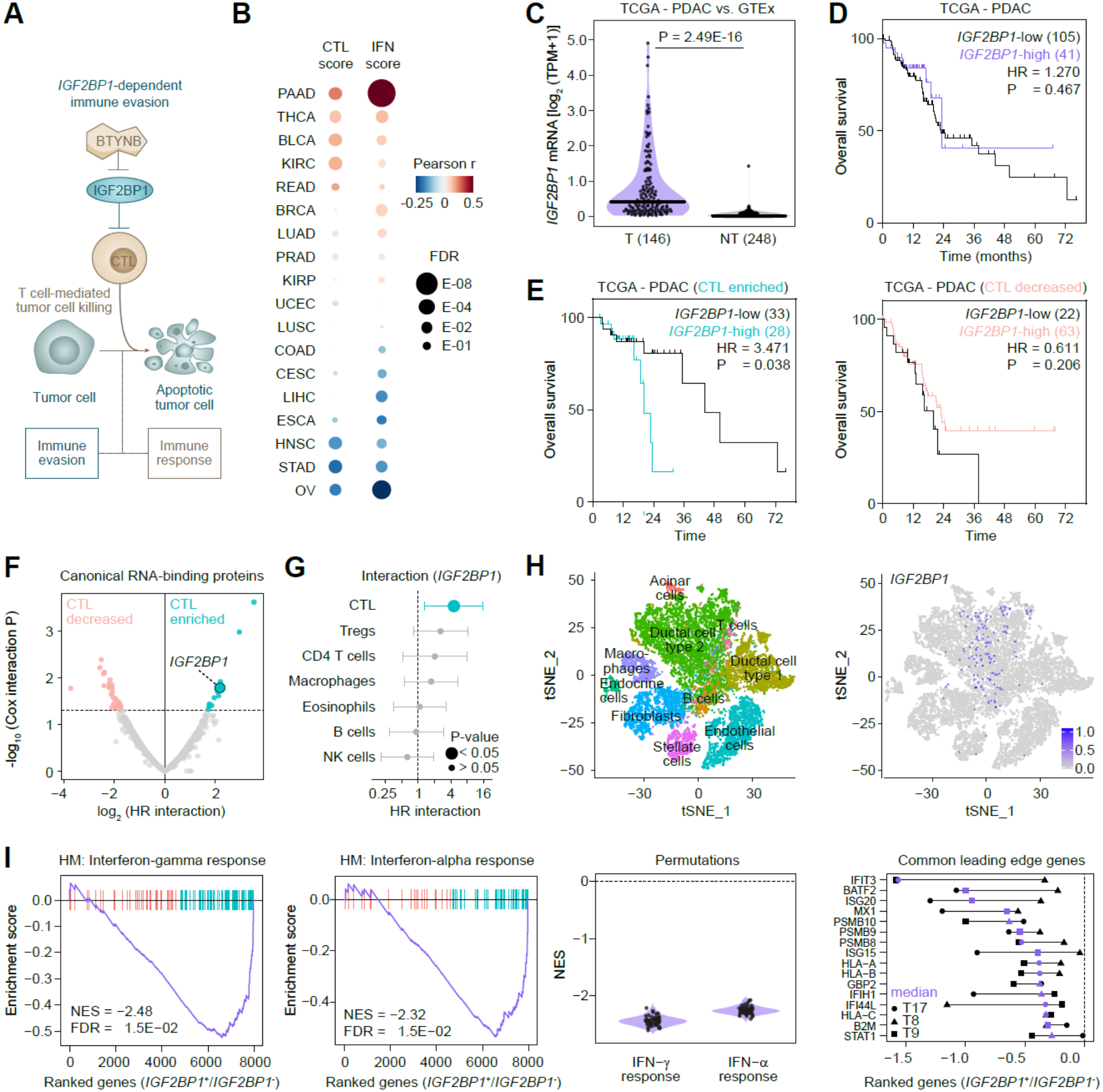
IGF2BP1 links CTL context to attenuated interferon responses in PDAC. **(A)** Schematic of IGF2BP1-dependent immune evasion. **(B)** Pan-cancer associations of IGF2BP1 with CTL and interferon (IFN) scores. Color indicates Pearson correlation coefficient and point size indicates FDR across TCGA carcinoma cohorts. **(C)** IGF2BP1 mRNA expression in TCGA-PDAC tumors (T, n=146) and non-malignant pancreas from GTEx (NT, n=248). **(D, E)** Overall survival according to IGF2BP1 expression in the entire TCGA-PDAC cohort (D) and stratified by CTL-enriched and CTL-decreased tumors (E). IGF2BP1-high and IGF2BP1-low groups were defined using the median expression across the entire cohort, with the same cutoff applied to both CTL subgroups. Sample numbers, hazard ratios and log-rank P values are shown. **(F)** Volcano plot of CTL-dependent prognostic interactions across canonical RNA-binding proteins, highlighting IGF2BP1. **(G)** Interaction HRs for IGF2BP1 across immune-cell contexts. **(H)** t-SNE visualization of annotated pancreatic cell populations (left) and IGF2BP1 expression (right) in the Peng et al. scRNA-seq dataset. **(I)** GSEA comparing IGF2BP1-positive and IGF2BP1-negative malignant ductal type 2 cells. Left, enrichment plots for Hallmark interferon-gamma and interferon-alpha responses; middle, distributions of normalized enrichment scores (NES) across 50 independent control-cell matching iterations; right, ranked expression differences of common leading-edge genes. Extended analyses are provided in Supplementary Tables T1 and T2.

To examine the clinical relevance of this association, we first assessed IGF2BP1 expression and patient survival in PDAC. IGF2BP1 mRNA was significantly elevated in TCGA-PDAC compared with non-malignant pancreatic tissue from GTEx (Fig. 1C). However, without considering the CTL context, IGF2BP1 expression did not significantly stratify overall survival in the PDAC cohort (Fig. 1D). We therefore asked whether its prognostic association depended on the CTL context of the tumor. Stratification into CTL-enriched and CTL-decreased tumors based on CIBERSORT deconvolution revealed distinct prognostic patterns: in CTL-enriched PDAC, high IGF2BP1 expression was associated with shorter median overall survival (18.9 versus 44.4 months for IGF2BP1-low; log-rank P = 0.050), whereas no corresponding adverse association was observed in CTL-decreased tumors (Fig. 1E). These findings suggest that the adverse prognostic association of IGF2BP1 is particularly evident in tumors containing a substantial cytotoxic immune component.

To test whether this CTL dependence was specific to IGF2BP1 or reflected a broader feature of RNA-binding proteins, we systematically screened canonical RBPs using median expression stratification and Cox interaction analyses between RBP expression and CTL context. We found pronounced CTL-dependent shifts in prognostic associations for only a small subset of RBPs, with IGF2BP1 ranking among the top three RBPs showing an adverse association in the CTL-enriched context (Fig. 1F; Supplementary Table T1). We next asked whether this interaction was specific to CTLs or similarly observed for other immune-cell populations. Comparing IGF2BP1 interactions across immune-cell contexts identified the strongest effect for CTLs, whereas Tregs, CD4 T cells, macrophages, eosinophils, B cells and NK cells showed weaker, non-significant interactions (Fig. 1G). These analyses indicate that the prognostic relevance of IGF2BP1 is not simply determined by its expression level or by general immune infiltration, but is specifically shaped by the cytotoxic immune context of PDAC.

This raised the question of whether IGF2BP1 acts within malignant cells to modulate their response to an existing immune environment. To identify the cellular source of IGF2BP1 in PDAC, we analyzed the single-cell transcriptomic dataset of Peng et al.^19^ in which malignant epithelial cells were annotated as ductal type 2 cells. IGF2BP1 expression localized predominantly to this population and was largely absent from immune and stromal cells (Fig. 1H). We therefore asked whether IGF2BP1 expression marks a distinct immune-responsive state within these malignant cells. Comparing IGF2BP1-positive and IGF2BP1-negative ductal type 2 cells matched for sequencing depth by gene set enrichment analysis revealed strong depletion of both Hallmark interferon-γ and interferon-α response programs in IGF2BP1-positive cells (Fig. 1I; Supplementary Table T2). To test the robustness of this association, we repeated the analysis using multiple sequencing-depth-matched control populations randomly sampled from IGF2BP1-negative ductal type 2 cells. The negative enrichment of both interferon-response signatures was consistently retained across permutations (Fig. 1I). Both signatures showed concordant negative enrichment across tumors and shared leading-edge genes involved in interferon signaling, antigen processing and immune recognition. Thus, although IGF2BP1 is associated with CTL– and interferon-rich PDAC at the tumor level, IGF2BP1-positive malignant cells themselves display attenuated interferon-response programs. This apparent paradox distinguishes PDAC from the predominantly immune-low context associated with IGF2BP1 in other tumor entities and suggests that IGF2BP1 may enable malignant cells to resist, rather than evade, an existing antitumor immune response.

### IGF2BP1 uncouples interferon-responsive MHC-I and PD-L1 expression in PDAC cells

To test whether IGF2BP1 directly controls interferon-responsive programs in PDAC cells, we depleted IGF2BP1 in the PANC-03.27 model and performed RNA sequencing. IGF2BP1 loss induced broad transcriptional changes (Fig. 2A). Consistent with effective perturbation of the IGF2BP1-regulated RNA network, a curated set of IGF2BP1-bound transcripts was strongly depleted following knockdown (Fig. 2B)^20^. Notably, the Hallmark interferon-γ response was the top positively enriched gene set following IGF2BP1 depletion, with the interferon-α response ranking second (Fig. 2C; Supplementary Table T3). Thus, IGF2BP1 is not merely associated with an interferon-low state in human PDAC cells but actively maintains this state, which can be reversed by IGF2BP1 depletion.

**Figure 2.**
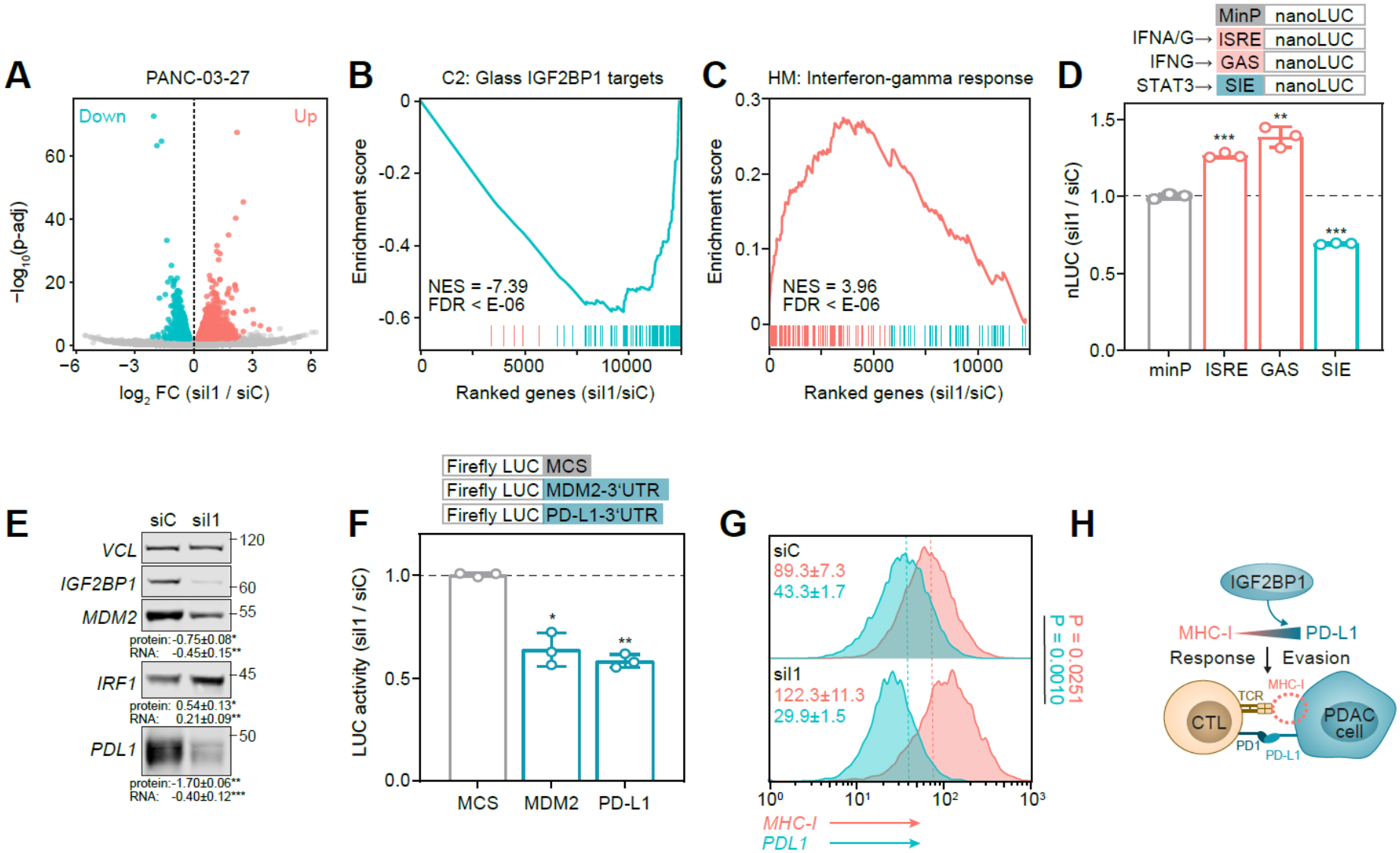
IGF2BP1 suppresses interferon signaling and favors immune evasion in PDAC cells. **(A)** Differential gene expression after IGF2BP1 depletion in PANC03.27 cells. **(B,C)** GSEA showing depletion of curated IGF2BP1 targets (B) and induction of the Hallmark interferon-gamma response (C). **(D)** NanoLuc reporter activity for ISRE, GAS and STAT3-responsive SIE elements after IGF2BP1 depletion; minimal promoter (minP) served as reference. **(E)** Western blot analysis of IGF2BP1, MDM2, IRF1 and PD-L1 following IGF2BP1 depletion. Relative protein and RNA changes are indicated. Vinculin (VCL) served as loading control. **(F)** Reporter activity of constructs containing the MDM2 or PD-L1 3′UTR relative to MCS control after IGF2BP1 depletion. **(G)** Representative flow-cytometric distributions of MHC-I and PD-L1 in control and IGF2BP1-depleted cells. **(H)** Model of IGF2BP1-dependent regulation of the MHC-I/PD-L1 balance. Data are presented as mean ± SD from independent biological experiments. Statistical significance was determined using two-sided Student’s t-tests for experimental comparisons. GSEA significance was assessed using permutation-based FDR.

We next asked how IGF2BP1 depletion alters interferon signaling at the pathway level. Transcriptional reporter assays showed increased activity of both the interferon-stimulated response element (ISRE) and gamma-activated sequence (GAS), consistent with enhanced interferon-responsive transcription, whereas the activity of the STAT3-induced element (SIE) was reduced (Fig. 2D). This shift was accompanied by decreased MDM2 and increased IRF1 protein abundance (Fig. 2E), consistent with the IGF2BP1–MDM2–IRF1 regulatory axis previously defined in ovarian cancer^16^. Strikingly, however, activation of interferon-responsive transcription did not translate into the expected concomitant increase in PD-L1. Instead, PD-L1 abundance decreased upon IGF2BP1 depletion (Fig. 2E). Reporter constructs carrying the MDM2 or PD-L1 3′ untranslated regions likewise showed reduced activity following IGF2BP1 depletion, supporting post-transcriptional control of both transcripts by IGF2BP1 (Fig. 2F). Thus, IGF2BP1 does not simply suppress interferon signaling in PDAC cells but uncouples its downstream outputs, restraining the IRF1 axis while sustaining PD-L1 expression independently of interferon-responsive transcription.

We determined how this molecular uncoupling translates to the tumor-cell surface. IGF2BP1 depletion increased MHC-I abundance while simultaneously reducing PD-L1, shifting antigen presentation and inhibitory checkpoint display in opposite directions (Fig. 2G). Together, these findings establish that IGF2BP1 selectively uncouples two key interferon-responsive outputs in PDAC cells: it restrains surface MHC-I expression while sustaining PD-L1 abundance (Fig. 2H). In the CTL-enriched context identified in human PDAC, this regulatory configuration provides a mechanism by which malignant cells may remain resistant to an ongoing antitumor immune response.

### Genetic and pharmacological IGF2BP1 perturbation enhances immune-mediated killing

To investigate whether the IGF2BP1-dependent shift in MHC-I and PD-L1 expression translates into increased susceptibility of PDAC cells to immune-mediated killing, we performed co-culture experiments. HLA-matched peripheral blood mononucleated cells (PBMCs) were co-cultured with PDAC cells following either IGF2BP1 depletion or pharmacological inhibition with BTYNB, and tumor-cell apoptosis was quantified by caspase-3/7 activation (Fig. 3A). Across the basal-like PANC03.27, undifferentiated PANC-1 and classical CAPAN-1 models, the effects of IGF2BP1 perturbation in monoculture were variable and comparatively modest. In the presence of PBMCs, however, both IGF2BP1 depletion and BTYNB treatment consistently enhanced tumor-cell apoptosis (Fig. 3B). Mixed-effects modeling confirmed contributions of both immune-cell exposure and IGF2BP1 perturbation, with their interaction supporting that IGF2BP1 targeting enhances the susceptibility of PDAC cells to immune-mediated killing. Thus, the molecular switch induced by IGF2BP1 perturbation translates into increased susceptibility to immune-mediated tumor-cell killing across phenotypically distinct PDAC models.

**Figure 3.**
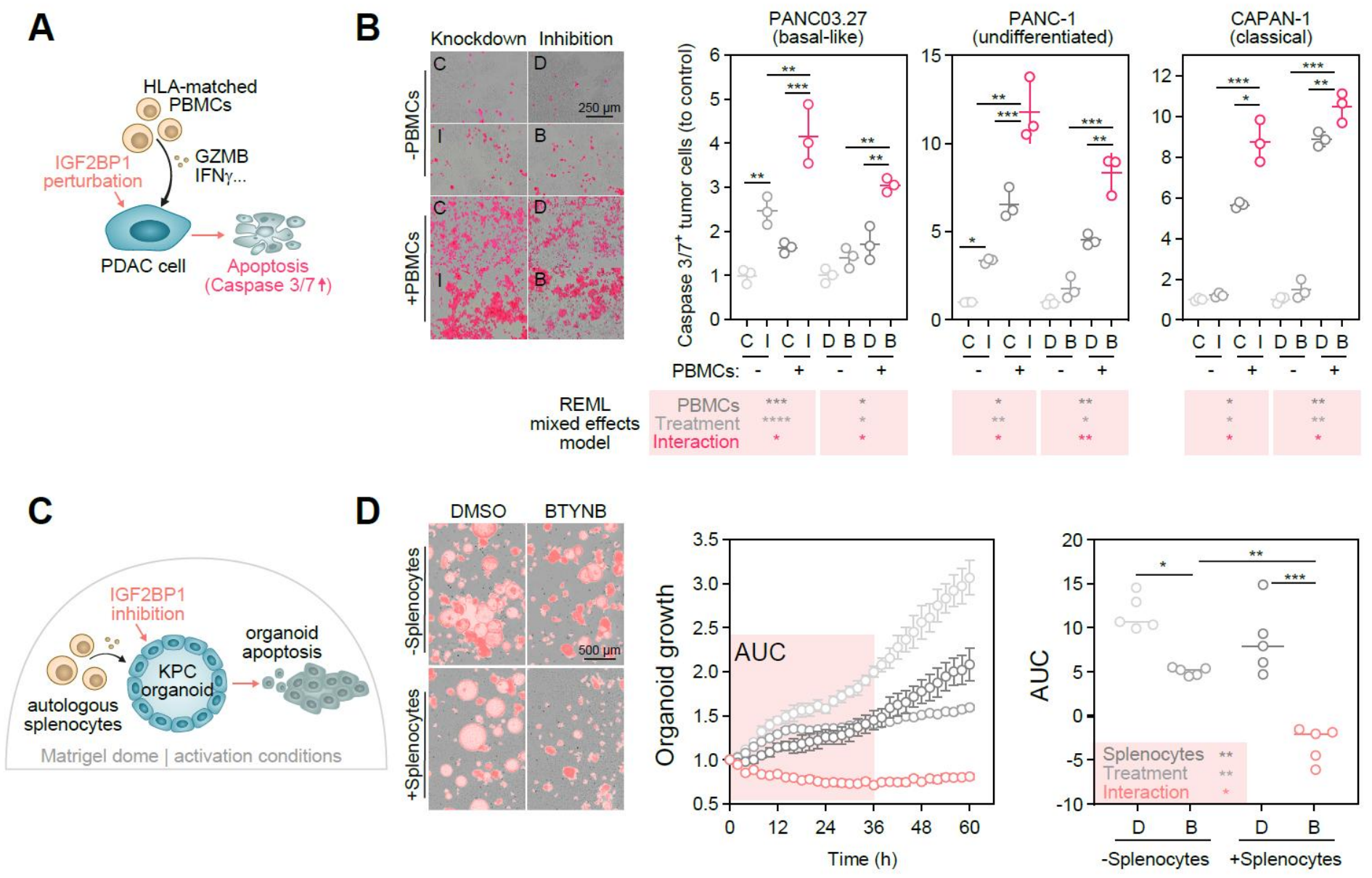
IGF2BP1 perturbation enhances immune-mediated killing of PDAC cells and organoids. **(A)** Schematic of HLA-matched PBMC co-culture following IGF2BP1 perturbation. **(B)** Representative Incucyte images and quantification of caspase-3/7-positive tumor cells (pink overlayed masks) following control siRNA (C), IGF2BP1 siRNA (I), DMSO (D), or BTYNB (B) treatment, in the absence or presence of PBMCs, in PANC03.27, PANC-1, and CAPAN-1 cells. Results of restricted maximum likelihood (REML) mixed-effects analyses are summarized below the plots. **(C)** Schematic of KPC-derived PDAC organoid co-culture with autologous splenocytes. **(D)** Representative organoid images, longitudinal growth curves over 60 h, and corresponding area-under-the-curve (AUC) quantification following DMSO or BTYNB treatment in the absence or presence of splenocytes. AUC values were analyzed by two-way ANOVA with Šídák’s multiple-comparisons test; main effects and interaction significance are indicated.

To determine whether this immune-sensitizing effect is retained in a more complex three-dimensional tumor model, we established KPC-derived PDAC organoid co-cultures with autologous, tumor-primed splenocytes (Fig. 3C). Vehicle-treated organoids progressively expanded over time. Splenocyte exposure reduced organoid growth, as did pharmacological IGF2BP1 inhibition with BTYNB, but organoids continued to expand under either condition alone. Strikingly, combining BTYNB with splenocytes converted growth inhibition into net organoid regression, resulting in a progressive reduction in organoid size (Fig. 3D). AUC analysis resolved contributions of splenocyte exposure, BTYNB treatment and their interaction, supporting that IGF2BP1 inhibition enhances the antitumor activity of the pre-existing immune response. Together, these findings extend the immune-sensitizing effect of IGF2BP1 targeting from human 2D co-cultures to a three-dimensional autologous PDAC model, in which neither immune-cell exposure nor IGF2BP1 inhibition alone prevented tumor growth, whereas their combination induced organoid regression.

### Human PDACs display distinct spatial CTL phenotypes that are not reducible to stromal architecture

We next established a spatial framework in human PDAC to determine how CTL localization relates to tissue architecture. A commercial pancreatic tissue microarray (TMA) was analyzed by cyclic multiplex immunofluorescence for IGF2BP1, CD8, CD3 and panCK, followed by QuPath-based cell and tissue segmentation (Fig. 4A). Tumors were classified using a hierarchical spatial CTL scheme. Samples containing <3% CTLs were defined as CTL-desert. Tumors with ≥3% CTLs were separated according to intratumoral localization, with <20% of CTLs within panCK-positive tumor regions defining CTL-excluded and ≥20% defining CTL-inflamed tumors (Fig. 4B). Representative examples illustrate the marked differences in CTL abundance and tumor access among the three phenotypes (Fig. 4C).

**Figure 4.**
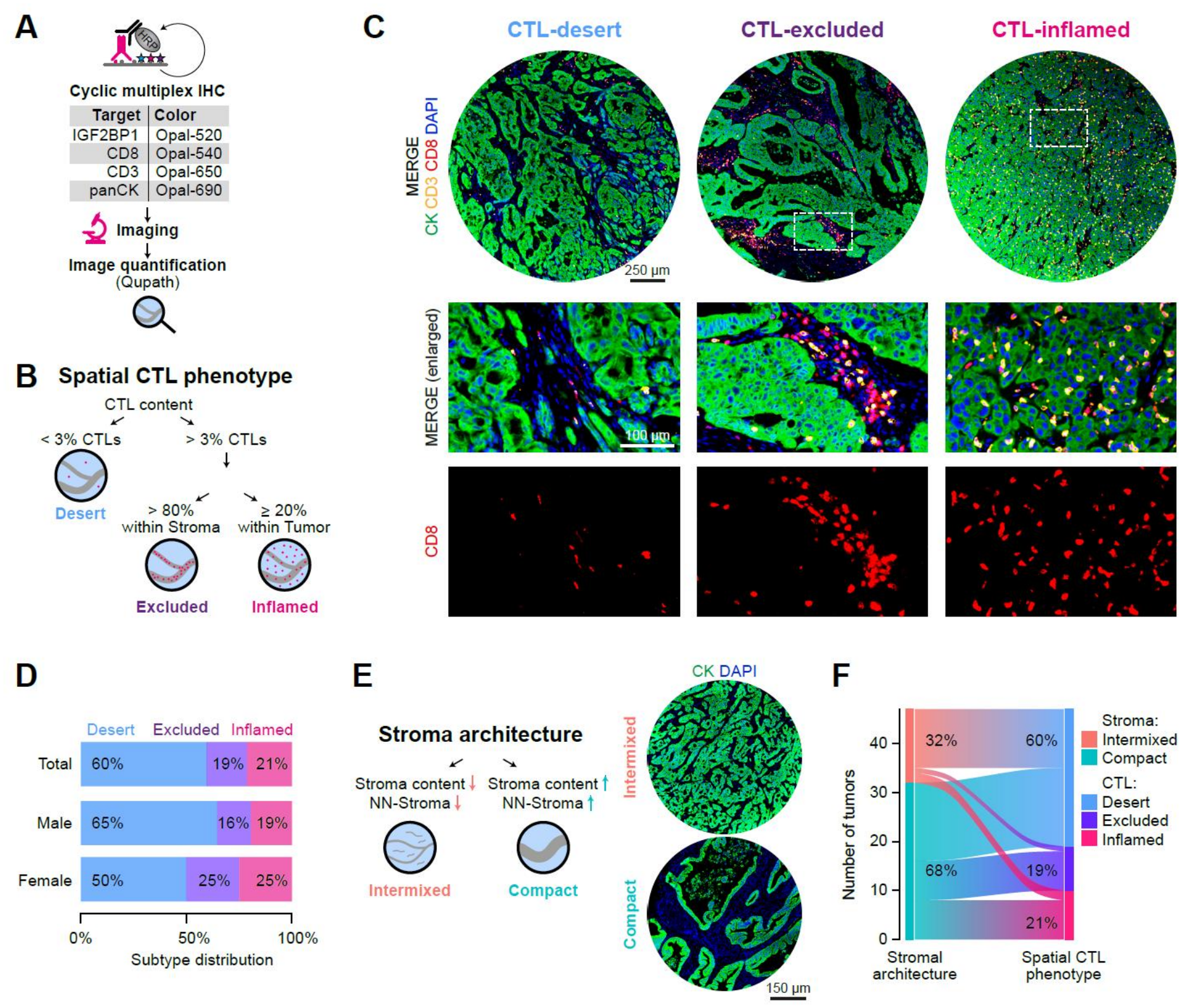
Spatial CTL phenotypes and stromal architecture define non-equivalent dimensions of human PDAC. **(A)** Cyclic multiplex immunofluorescence workflow using IGF2BP1, CD8, CD3 and panCK followed by QuPath-based image quantification. **(B)** Hierarchical classification of spatial CTL phenotypes. Tumors with <3% CTLs were classified as CTL-desert. Tumors with ≥3% CTLs were classified as CTL-excluded when <20% of CTLs localized within tumor regions and CTL-inflamed when ≥20% localized within tumor regions. **(C)** Representative multiplex images of CTL-desert, CTL-excluded and CTL-inflamed tumors with enlarged regions and CD8 single-channel views. **(D)** Distribution of spatial CTL phenotypes in the full cohort and by sex. **(E)** Schematic and representative images of intermixed and compact stromal architecture. Stroma architecture was classified by stroma cell content (intermixed < 33%; compact ≥ 33%) and stroma cell nearest neighbor (NN) scores. **(F)** Sankey diagram illustrating the relationship between stromal architecture and spatial CTL phenotype. Percentages indicate marginal distributions. Patient metadata are provided in Supplementary Table T4.

Across 47 PDAC TMA cores, CTL-desert tumors constituted 60% of the cohort, CTL-excluded tumors 19% and CTL-inflamed tumors 21% (Fig. 4D; Supplementary Table T4). The distribution differed descriptively between male and female samples, with CTL-excluded and CTL-inflamed phenotypes together accounting for a larger fraction of tumors from female patients. Given the limited cohort size, these sex-associated differences were treated as exploratory rather than as evidence for a sex-specific immune phenotype. In contrast, CTL phenotype was not significantly associated with patient age, tumor stage or grade (Supplementary Table T4), indicating that the observed spatial immune states were not readily explained by these clinicopathological parameters.

Because PDAC immune exclusion is frequently attributed to its desmoplastic architecture, we next examined stromal organization independently of CTL localization. Cores were categorized according to their overall tumor–stroma organization as displaying either compact or intermixed architecture, supported by quantitative measures of stromal content and local organization (Fig. 4E). Compact architecture predominated in the cohort (68%), whereas 32% of tumors displayed a more intermixed tumor–stroma pattern (Fig. 4F). Notably, compact architecture predominated not only in CTL-excluded tumors (89%) but also in CTL-inflamed tumors (80%), despite the marked difference in tumor access that defines these two immune phenotypes. Even among CTL-desert tumors, 57% displayed compact and 43% intermixed architecture. Accordingly, stromal architecture was not significantly associated with spatial CTL phenotype (Fisher’s exact test, P = 0.172; Fig. 4F). Thus, stromal organization alone does not appear sufficient to explain whether CTLs remain excluded from tumor regions or gain access to malignant cells. This points to additional determinants of tumor–T-cell interaction beyond tissue architecture and prompted us to examine whether tumor-cell-intrinsic IGF2BP1 expression is associated with T-cell accessibility in human PDAC.

### IGF2BP1-positive tumor cells show reduced spatial association with T cells in human PDAC

Having defined spatial CTL phenotypes independently of IGF2BP1, we next asked how IGF2BP1 expression relates to the immune landscape of human PDAC. To determine whether IGF2BP1 expression is associated with distinct spatial CTL phenotypes, we quantified IGF2BP1 protein across the tissue microarray. IGF2BP1 abundance was significantly higher in PDAC than in non-malignant pancreatic tissue (Fig. 5A,B). Within PDAC, IGF2BP1 expression differed across spatial CTL phenotypes, with the highest levels observed in CTL-excluded tumors and lower expression in CTL-desert tumors (Fig. 5B). Representative multiplex images similarly showed low IGF2BP1 signal in CTL-desert tumors and higher, heterogeneous expression in CTL-excluded and CTL-inflamed tumors (Fig. 5A). Thus, IGF2BP1 is not a marker of immune absence but is enriched in tumors in which T cells are present without necessarily gaining access to malignant cells.

**Figure 5.**
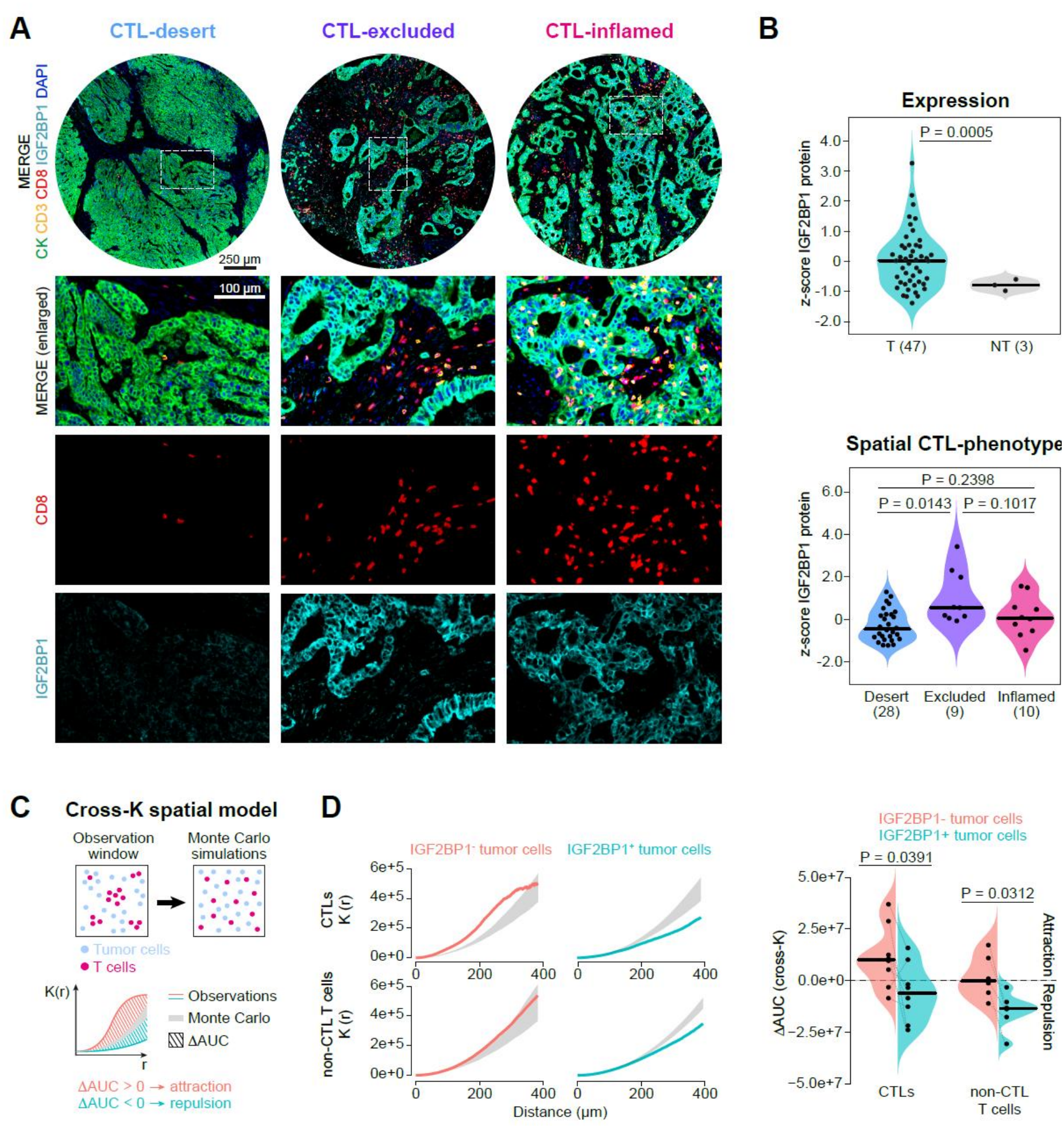
IGF2BP1-positive tumor cells show reduced spatial association with T cells in human PDAC. **(A)** Representative multiplex images of CTL-desert, CTL-excluded and CTL-inflamed PDAC with enlarged regions and CD8 and IGF2BP1 single-channel views. **(B)** IGF2BP1 protein expression in PDAC tumors (T, n=47) versus non-malignant pancreatic tissue (NT, n=3), and across spatial CTL phenotypes. Tumor versus non-malignant tissue was compared using the Mann–Whitney U test; differences across CTL phenotypes were assessed using the Kruskal–Wallis test. **(C)** Schematic of the cross-K spatial analysis. Observed cross-K curves were compared with gray Monte Carlo simulation envelopes. The integrated difference between the observed curve and the midpoint of the simulation envelope was calculated as ΔAUC. Positive and negative ΔAUC values indicate increased spatial association and relative spatial segregation, respectively. **(D)** Representative cross-K curves for CTLs and non-CTL T cells relative to IGF2BP1-negative and IGF2BP1-positive tumor cells, together with ΔAUC summaries across samples. Paired comparisons were performed using the Wilcoxon signed-rank test. P values are indicated.

To test whether IGF2BP1 expression is associated with T-cell access at the level of individual tumor cells, we compared the spatial relationships of CTLs and non-CTL T cells with IGF2BP1-positive and IGF2BP1-negative malignant cells using Cross-K analysis (Fig. 5C). Spatial association was summarized as ΔAUC relative to Monte Carlo-derived reference distributions, with higher and lower values reflecting greater and reduced spatial association, respectively. We found that both CTLs and non-CTL T cells showed reduced spatial association with IGF2BP1-positive compared with IGF2BP1-negative tumor cells (Fig. 5D).

Across analyzed tumors, ΔAUC was significantly lower for IGF2BP1-positive cells for both CTLs and non-CTL T cells (Fig. 5D). Thus, the presence of T cells within a tumor does not translate into equivalent spatial association with all malignant cells. Instead, IGF2BP1-positive tumor cells occupy local neighborhoods characterized by reduced T-cell association. Together with the increased immune-mediated killing following IGF2BP1 perturbation, these findings resolve the apparent paradox identified in CTL-enriched PDAC: T cells can be present, yet IGF2BP1-positive tumor cells remain spatially separated from and functionally more resistant to T-cell attack.

## Discussion

This study identifies IGF2BP1 as a tumor-cell-intrinsic regulator of immune resistance in PDAC and links its activity to the spatial organization of the human tumor microenvironment. Unlike its association with an immune-poor phenotype in ovarian cancer^16^, IGF2BP1 showed its strongest adverse clinical association in CTL-enriched PDAC, despite attenuated interferon-response programs in IGF2BP1-positive malignant cells. Genetic and pharmacological perturbation increased susceptibility to immune-mediated killing, while spatial profiling revealed reduced T-cell association with IGF2BP1-positive tumor cells. Together, these findings suggest that IGF2BP1 enables malignant cells to resist immune attack even in tumors containing CTLs, extending its established oncogenic functions to a clinically relevant form of immune resistance.

Emerging evidence implicates IGF2BP1 in immune evasion across several cancer entities, with most mechanistic studies focusing on PD-L1 regulation. In bladder and colorectal cancer, IGF2BP1 stabilizes PD-L1 mRNA through m⁶A-dependent mechanisms^21,22^, whereas in hepatocellular carcinoma, IGF2BP1-mediated MYC stabilization has been linked to increased PD-L1 transcription^23^. However, IGF2BP1 also regulates broader immune-response programs. Its depletion enhances responses to PD-1 blockade in melanoma^17^ and anti-GD2 immunotherapy in neuroblastoma^24^. In our previous work in ovarian cancer, we demonstrated that IGF2BP1 sustains MDM2 expression, thereby promoting IRF1 degradation and suppressing MHC-I expression, while simultaneously maintaining PD-L1 expression. This regulatory mechanism limits the efficacy of PD-1 blockade^16^. Together, these findings establish IGF2BP1 as a multifaceted regulator of immune resistance, with potential relevance to PDAC, where conventional checkpoint blockade remains largely ineffective^1^.

Our findings extend the IGF2BP1–MDM2–IRF1 regulatory axis to PDAC. IGF2BP1 depletion enhanced interferon-responsive transcription, reduced MDM2 and increased IRF1 and MHC-I surface expression, while simultaneously decreasing PD-L1. This uncoupling is particularly relevant because interferon signaling normally promotes both antigen presentation and compensatory PD-L1 induction^8,25^. Rather than uniformly suppressing interferon signaling, IGF2BP1 selectively shifts its downstream outputs toward immune resistance. This coordinated regulation is consistent with its broader role in controlling functionally related RNA networks^10,17,20,26,27^. Importantly, these molecular changes are accompanied by increased susceptibility to immune-mediated killing, although the individual contributions of MHC-I and PD-L1 remain to be established.

Indeed, IGF2BP1 depletion or pharmacological inhibition consistently enhanced immune-mediated killing across molecularly distinct human PDAC models, despite variable effects on apoptosis in monoculture. This reveals an immune-sensitizing function beyond its established tumor-cell-autonomous effects^10–12,20,28^. The effect was particularly striking in KPC-derived organoids co-cultured with autologous, tumor-primed splenocytes. While PDAC organoid–immune co-cultures have previously demonstrated the contribution of immune and tumor-intrinsic resistance mechanisms to therapeutic responses^29–31^, our experiments establish the functional impact of pharmacological IGF2BP1 inhibition in this setting. BTYNB or autologous splenocytes alone attenuated organoid expansion, whereas their combination converted growth inhibition into net organoid regression. This transition highlights the potential of IGF2BP1 targeting to enhance an existing antitumor immune response rather than relying exclusively on direct suppression of malignant-cell growth.

Additional mechanisms may further contribute to IGF2BP1-mediated immune resistance. In hepatocellular carcinoma, IGF2BP1-dependent MYC stabilization promotes glycolysis and impairs CD8⁺ T-cell cytotoxicity^23^. Given the importance of metabolic competition and immunosuppressive metabolites in PDAC^32^, metabolic reprogramming represents another potential route to immune escape. YAP1, a major regulator of PDAC progression and metabolism^33^, is also post-transcriptionally regulated by IGF2BP1, as demonstrated in our recent work^12^. Thus, IGF2BP1-dependent control of MYC and YAP1-associated mechanisms and programs^12,34^ may contribute to metabolic immune resistance alongside its effects on antigen presentation and checkpoint expression, providing an additional avenue for future investigation.

The immune-sensitizing effects of IGF2BP1 inhibition may explain why its adverse prognostic association is most pronounced in CTL-enriched PDAC. However, the presence of CTLs does not necessarily imply effective tumor-cell access or immune control. Previous studies demonstrated that the spatial proximity of CTLs to malignant cells is associated with improved survival in PDAC^35,36^, whereas collagen I and αSMA-positive fibroblasts were not associated with reduced T-cell accumulation^35^. Consistent with this complexity, our multiplex analysis revealed heterogeneous CTL distribution, with approximately 40% of tumors classified as CTL-excluded or CTL-inflamed. Compact stromal architecture was common in both groups, indicating that stromal organization alone does not determine CTL localization. These observations align with spatial and single-cell studies highlighting the heterogeneity of immune-cell distribution and functional states in PDAC^37,38^. Thus, immune-cell abundance, spatial accessibility and tumor-cell-intrinsic resistance represent distinct but interconnected dimensions of the PDAC immune landscape.

This relationship is particularly relevant for IGF2BP1. Its expression was highest in CTL-excluded rather than CTL-desert tumors, while spatial cross-K analysis revealed reduced association of both CTLs and non-CTL T cells with IGF2BP1-positive compared with IGF2BP1-negative malignant cells. This pattern is consistent with previous spatial studies linking limited T-cell proximity to malignant cells with adverse outcomes in PDAC^36^. Although these associations do not establish that IGF2BP1 directly drives T-cell exclusion, they complement our functional evidence that IGF2BP1 inhibition enhances immune-mediated killing. Together, these findings suggest that IGF2BP1 may protect malignant cells from effective immune engagement even within T-cell-containing tumors. Whether T-cell-derived signals induce IGF2BP1 expression, favor the selection of resistant IGF2BP1-positive cells, or reflect a shared upstream tumor state remains to be determined.

This concept also offers a therapeutic perspective. Personalized neoantigen vaccination has demonstrated that tumor-reactive T-cell responses can be induced in PDAC^39^. However, effective T-cell priming may need to be complemented by strategies that overcome tumor-cell-intrinsic resistance. By increasing malignant-cell susceptibility to immune attack, IGF2BP1 inhibition could enhance approaches that generate or reactivate antitumor T cells, including vaccination and checkpoint blockade. Our findings, together with previous reports of improved immunotherapy responses following IGF2BP1 depletion in other tumor models ^16,17,24^, provide a rationale for testing such combinations in PDAC.

Several limitations should be considered. The survival and spatial analyses are observational, and TMA cores capture only limited regions of individual tumors. Although genetic depletion supports a tumor-cell-intrinsic contribution to immune sensitization, the co-culture experiments do not resolve antigen specificity or establish the individual contributions of MHC-I and PD-L1 to immune-mediated killing. Moreover, direct effects of BTYNB on immune cells cannot be excluded, and therapeutic efficacy remains to be demonstrated in vivo in PDAC. Larger spatial cohorts and whole-tissue analyses will help establish how IGF2BP1-associated immune neighborhoods vary within tumors and relate to clinical outcomes. More complex organoid models may clarify the contributions of stromal and immune compartments, while pharmacologically optimized IGF2BP1 inhibitors will be important for evaluating the therapeutic potential of this approach.

In conclusion, our findings establish IGF2BP1 as a context-dependent regulator of immune resistance in PDAC. By uncoupling interferon-responsive antigen presentation from PD-L1 expression, IGF2BP1 reduces malignant-cell susceptibility to immune-mediated killing. Its adverse clinical association in CTL-enriched tumors and reduced local T-cell association further demonstrate that immune-cell presence does not necessarily translate into effective tumor control. These findings identify tumor-cell-intrinsic RNA regulation as a potential therapeutic vulnerability and position IGF2BP1 targeting as a strategy to enhance antitumor immunity in PDAC.

## Materials and Methods

### Human studies

This study included publicly available bulk RNA sequencing (RNA-seq) data from The Cancer Genome Atlas (TCGA) and single-cell RNA sequencing (scRNA-seq) data (PRJCA001063) previously published by Peng et al.^19^. RNA-seq data generated in this study are available through the Gene Expression Omnibus (GEO) under accession number GSE319148. Multiplex immunofluorescence imaging was performed on a commercially available human pancreatic ductal adenocarcinoma tissue microarray (TMA). Available clinicopathological information is summarized in Supplementary Table T4. As the study used publicly available datasets and commercially obtained, de-identified human tissue specimens, no additional institutional ethics approval was required.

### Cell culture, transfection and pharmacological perturbation

Cell lines were obtained from the American Type Culture Collection (ATCC, Manassas, VA, USA) and maintained at 37 °C in a humidified atmosphere containing 5% CO₂. PANC03.27 (RRID: CVCL_1635), PANC-1 (RRID: CVCL_0480), CAPAN-1 (RRID: CVCL_0237), HEK293T/R-Spondin-1 (RRID: CVCL_RU09), and L-Wnt-3A (RRID: CVCL_0635) cells were cultured in DMEM supplemented with 10% fetal bovine serum (FBS). For PANC03.27 cells, the medium was additionally supplemented with insulin–transferrin–selenium (ITS). HEK293T/R-Spondin-1 and L-Wnt-3A cells were maintained under selection with 300 µg/mL Zeocin and 400 µg/mL G418, respectively (both Thermo Fisher Scientific). To generate R-Spondin-1– and Wnt-3A-conditioned media, the respective producer cell lines were cultured for 48 h in Advanced DMEM/F-12 supplemented with 1% HEPES, 1% GlutaMAX, and 1% penicillin–streptomycin (all Thermo Fisher Scientific).

Transfections were performed as previously described^12^ using Lipofectamine RNAiMAX for siRNA-mediated knockdown and Lipofectamine 3000 (both Thermo Fisher Scientific) for reporter assays. BTYNB was synthesized and applied as previously described^11^. Unless otherwise stated, cell-based experiments were performed in three independent biological replicates. siRNA sequences, reporter plasmids, and additional reagents are listed in Supplementary Table T5.

### RNA isolation, RNA sequencing and differential expression analysis

Total RNA was isolated using TRIzol according to the manufacturer’s instructions, and RNA integrity was assessed using a Bioanalyzer 2100 (Agilent). RNA sequencing was performed by Novogene (Munich, Germany) on a NovaSeq 6000 platform after poly(A) enrichment and strand-specific library preparation. Low-quality read ends and adapter sequences were trimmed using Cutadapt v2.8. Reads were aligned to the human genome (UCSC GRCh38) using HISAT2 v2.1.0, and gene-mapped reads were summarized with FeatureCounts using Ensembl GRCh38.100 annotation. Differential gene expression was determined with DESeq2 v1.40.2 via the Galaxy platform. Gene set enrichment analysis (GSEA) used Wald statistics from IGF2BP1-depleted versus control samples for gene ranking and Hallmark and C2-CGP gene-set collections. Extended enrichment results are provided in Supplementary Table T3.

### Public transcriptomic and survival analyses

To assess associations between IGF2BP1 expression and immune-related transcriptional programs across TCGA carcinoma cohorts, CTL and interferon-response (IFN) signature scores were calculated as the mean of gene-wise z-standardized expression values. The CTL signature comprised CD8A, CD3E, CD247, GZMA, GZMB, and PRF1, whereas the IFN signature comprised IRF1, HLA-A, ISG15, CXCL10, TAP1, and B2M. Signature scores were calculated as the mean of gene-wise Z-scores and correlated with IGF2BP1 expression separately within the indicated carcinoma cohorts.

Gene-level RNA-seq read counts of TCGA primary tumor PDAC samples and GTEx V7 normal pancreas tissue were obtained via the GDC data portal (portal.gdc.cancer.gov) and the GTEx portal (gtexportal.org), respectively. Count data of both datasets were combined and normalized together via R/edgeR (v3.28.0)^40^, applying trimmed mean of M values (TMM) normalization^41^. CPM transformation was utilized to obtain normalized expression values.

Immune-stratified survival analyses were performed in R using expression data and CIBERSORT-derived immune-cell infiltration classifications obtained from the Kaplan–Meier Plotter (KMplot; https://www.kmplot.com) for the TCGA-PDAC-only cohort (n = 146)^42^. Patients were stratified by median gene expression. In addition to cytotoxic T lymphocytes (CTLs), IGF2BP1-associated survival was evaluated according to the available B-cell, CD4⁺ T-cell, eosinophil, macrophage, natural killer (NK) cell, and regulatory T-cell (Treg) classifications.

To assess CTL-dependent prognostic associations, RBP from the RBP census^43^ were systematically screened using R studio (2025.09.2 Build 418) and the survival package (https://github.com/therneau/survival)^44^. For each gene, patients were dichotomized at the median expression across the entire evaluable cohort. Separate Cox proportional hazards models were fitted for the full cohort and the CTL-low and CTL-high subgroups. Differences between CTL groups were assessed using Cox models incorporating an interaction term between dichotomized RBP expression and CTL classification. P values were adjusted for multiple testing across the screened RBPs using the Benjamini–Hochberg procedure. For visualization, the analysis was restricted to 272 canonical RBPs containing hnRNPK homology (KH) domains, RNA recognition motifs (RRM), double-stranded RNA-binding motifs (dsRM), R3H, and/or cold-shock domains (CSD). Volcano plots displayed the log2-transformed interaction hazard ratio against the negative log10-transformed nominal interaction P value. Results for the 272 canonical RBPs, including FDR-adjusted P values, are provided in Supplementary Table T1.

### Single-cell RNA-sequencing analyses

10X CellRanger output files of human PDAC and healthy control samples, described in Peng et al.^19^ have been obtained from the BioProject website (https://ngdc.cncb.ac.cn/bioproject/browse/PRJCA001063). Functions from the Seurat 5 R-package (v5.0.3)^45^ were utilized for quality filtering, expression level normalization and integration. First, distinct samples were processed independently. To exclude dead cells from further analyses, cells expressing less than 200 distinct genes or whose overall mitochondrial gene expression exceeded 20 %, determined by genes listed in MitoCarta v3^46^, have been removed from further analyses. Genes expressed in less than 20 cells were discarded and likely multiplet cells have been detected and removed utilizing the R-package scDblFinder v1.18.0^47^. Expression values were normalized using Seurat’s SCTransform v2 algorithm, employing the 2000 most variable genes and regressing for mitochondrial gene expression and cell cycle phase. Cell type annotations were assigned according to the information provided by the authors of the data set.

Subsequently, the distinct samples were integrated into one data set by merging individual Seurat object files, performing normalization using the SCTransform v2 algorithm as described above and finally integrated utilizing Seurat’s IntegrateLayers function and the CCA integration method. Cells lacking valid cell-type annotations or expressing fewer than 2,500 genes (‘nFeature_RNA’) were excluded. Following filtering, t-SNE was recalculated using the first ten principal components of the existing PCA reduction in Seurat v5^48^. IGF2BP1 expression was visualized across the annotated cell populations.

Differential gene expression analyses were performed on malignant ductal type 2 cells from three tumor samples (T8, T9, and T17) containing a substantial proportion of IGF2BP1-positive cells. Cells were classified as IGF2BP1-positive or IGF2BP1-negative based on detectable IGF2BP1 expression. To minimize confounding by differences in sequencing depth, each IGF2BP1-positive cell was matched with up to three IGF2BP1-negative cells from the same tumor, based on the number of detected transcripts (nCount_RNA) and genes (nFeature_RNA). Control cells were selected without replacement. Differential expression was analyzed separately for each tumor using Seurat’s FindMarkers function and the Wilcoxon rank-sum test (SCT assay, logfc.threshold = 0, min.pct = 0.1). Genes detected in all three differential expression analyses were ranked by their median log2 fold change across tumors, excluding IGF2BP1 itself. GSEA was performed using the fgsea package^49^ and MSigDB Hallmark gene sets^50^ obtained through msigdbr, with 10,000 permutations and gene set sizes between 15 and 500. To assess the robustness of the results, the matching procedure was repeated 50 times with randomized matching order, followed by differential expression and enrichment analyses using fgseaMultilevel. Results are provided in Supplementary Table T2.

### NanoLuc reporter assays

Interferon– and STAT-responsive transcriptional activity was quantified using NanoLuc reporter constructs containing an interferon-stimulated response element (ISRE), gamma-activated sequence (GAS), or STAT3-induced element (SIE). A minimal-promoter NanoLuc construct served as reference control. Reporter activities were normalized to the indicated internal control and expressed relative to control-transfected cells. Reporter constructs are listed in Supplementary Table T5.

### Western blotting and flow cytometry

Western blotting and flow cytometry were performed as previously described^12,16^. Protein abundance of IGF2BP1, MDM2, IRF1 and PD-L1 was assessed by Western blotting using vinculin as loading control. Cell-surface MHC-I and PD-L1 were quantified by flow cytometry using HLA-ABC and PD-L1 antibodies listed in Supplementary Table T5. Data were analyzed using FlowJo v10.8.1.

### T-cell-mediated tumor-cell killing assays

PDAC target cells were cultured in RPMI supplemented with 10% fetal bovine serum, 1% GlutaMAX and 1% penicillin/streptomycin. Cells were transfected or treated 24 h before addition of HLA-matched human peripheral blood mononuclear cells (PBMCs; CTL Europe) at an effector-to-target ratio of 5:1. The PBMC preparations were verified to be devoid of detectable NK cells and contained only minor proportions of non-T-cell populations, while retaining a heterogeneous CD3⁺ T-cell compartment. PBMCs were added in activation medium containing 10 nM IL-2 and human T-Activator CD3/CD28 Dynabeads (Thermo Fisher Scientific). Tumor-cell apoptosis was monitored using Incucyte Caspase-3/7 Green and an Incucyte S3 imaging system (Sartorius). Image analysis was performed using the adherent cell-by-cell analysis mode, with additional size-based filtering to preferentially identify tumor cells and minimize the contribution of immune cells. Tumor-cell segmentation masks were combined with caspase-3/7-positive signals to quantify apoptotic tumor cells. Genetic IGF2BP1 depletion and BTYNB treatment were compared with the corresponding control siRNA and vehicle conditions in the absence and presence of PBMCs.

### PDAC organoid generation and organoid-immune co-culture

Murine PDAC organoids and corresponding autologous splenocytes were isolated from a 14-week-old female KPC mouse. Pancreatic tumors and spleens were dissociated using a gentleMACS Octo Dissociator (Miltenyi Biotec) with the Mouse Tumor Dissociation Kit and Spleen Dissociation Kit, respectively, according to the manufacturer’s instructions. Cell suspensions were passed through 100-µm cell strainers. Tumor-derived cells were embedded in Matrigel (Corning) and expanded for 4–6 passages in Advanced DMEM/F-12 supplemented with 10% R-Spondin-1-conditioned medium, 10% Wnt-3A-conditioned medium, 1% HEPES, 1% GlutaMAX, 1% penicillin–streptomycin, 1× B27 supplement, 1× N-2 supplement, 10 mM nicotinamide, 1.25 mM N-acetylcysteine, 10 µM forskolin, 10 ng/mL FGF-10, 10 ng/mL Noggin, 5 ng/mL EGF, 5 µM Y-27632, 500 nM SB431542, 200 nM hydrocortisone, and 0.2% Primocin. Isolated splenocytes were cryopreserved in MACS Freezing Solution (Miltenyi Biotec) at −150 °C until use.

For immune co-culture experiments, organoids from different passages and corresponding autologous splenocytes were mixed with RPMI-based organoid co-culture medium supplemented with 10% R-Spondin-1-conditioned medium, 10% Wnt-3A-conditioned medium, 1% HEPES, 1% GlutaMAX, 1% penicillin–streptomycin, 1× B27 supplement, 1× N-2 supplement, 10 mM nicotinamide, 1.25 mM N-acetylcysteine, 10 ng/mL Noggin, 5 µM Y-27632, 500 nM SB431542, and 0.2% Primocin and containing 10 nM IL-2 and soluble anti-CD3 and anti-CD28 antibodies for splenocyte activation. Matrigel was subsequently added, and the mixture was dispensed as domes into 96-well plates using a multistep dispenser. After Matrigel polymerization, each well was overlaid with 100 µL of co-culture medium containing IL-2 and anti-CD3/CD28 antibodies, followed by 100 µL of medium containing BTYNB or DMSO at twice the intended final concentration. Organoid growth and apoptosis were monitored longitudinally for 60 h using an Incucyte imaging system. Experiments were performed in three independent biological replicates using organoids from three consecutive passages. Area-under-the-curve (AUC) values were calculated and analyzed by two-way ANOVA with Šídák’s multiple-comparisons correction using GraphPad Prism.

### Multiplex immunofluorescence and image analysis

Marker expression and immune-cell infiltration were analyzed in a commercially available pancreatic tissue microarray. Patient metadata are summarized in Supplementary Table T4. Slides were incubated at 65 °C for 3 h, de-waxed with xylene and ethanol, washed and fixed in 4% paraformaldehyde for 20 min. Antigen retrieval was performed using HIER9 at 96 °C for 20 min. Serial antibody staining was performed using the Opal7 system according to the manufacturer’s instructions. IGF2BP1, CD3, CD8 and pan-cytokeratin (panCK) were detected with the antibodies listed in Supplementary Table T5. Images were acquired on a Leica TCS-SP8X confocal microscope equipped with a white-light laser and hybrid detectors at 40× magnification. Time gating was used to minimize autofluorescence and spectral cross-talk.

### Tissue segmentation, phenotyping and spatial anaylses

Nuclei and cells were segmented using QuPath v0.4.3, and tissue regions were classified as panCK-positive tumor or panCK-negative stroma. Non-PDAC pancreatic malignancies were excluded, whereas normal pancreatic cores were retained as non-malignant reference tissue. Cores containing fewer than 3,000 detected nuclei were excluded. Cell classifications, nuclear centroid coordinates, and mean cytoplasmic fluorescence intensities were exported for downstream analyses. Threshold-based phenotyping identified CD3-positive, CD8-positive, panCK-positive, and IGF2BP1-positive cells. Cytotoxic T lymphocytes (CTLs) were defined by CD3/CD8 co-expression. Tumors containing fewer than 3% CTLs were classified as CTL-desert. Tumors with at least 3% CTLs were further categorized according to their intratumoral distribution: CTL-excluded tumors contained fewer than 20% of CTLs within tumor regions, whereas CTL-inflamed tumors contained at least 20% intratumoral CTLs.

Stromal architecture was assessed independently of CTL localization. For each core, stromal abundance and nearest-neighbor relationships between stromal and malignant cells were calculated from cell centroid coordinates. Tumors were classified as compact or intermixed based on stromal abundance and local stromal homotypy. The relationship between stromal architecture and CTL infiltration phenotypes was visualized using alluvial plots.

Spatial associations between T cells and IGF2BP1-positive or IGF2BP1-negative malignant cells were assessed using cross-type Ripley’s K-functions implemented in the spatstat R package^51^. Analyses were restricted to tumors containing sufficient T cells for spatial evaluation. Cross-K functions were calculated using border correction and compared with Monte Carlo simulation envelopes generated from 99 simulations within the corresponding observation windows. For each comparison, the deviation of the observed cross-K function from the midpoint of the Monte Carlo simulation envelope was integrated across the analyzed distance range to calculate ΔAUC. Positive and negative ΔAUC values indicate increased spatial association and relative spatial segregation, respectively. CTLs and non-CTL T cells were analyzed separately.

### Statistical analysis

Statistical analyses were performed using R v4.5.2 (RStudio v2025.06.2, Build 418) and GraphPad Prism 10. Individual data points are shown where applicable, and statistical tests are specified in the corresponding figure legends. Cox proportional hazards models were used for survival and interaction analyses. Two-group comparisons were performed using two-sided tests as indicated, and categorical distributions were compared using Fisher’s exact test where appropriate. P values <0.05 were considered statistically significant. Error bars represent standard deviations unless stated otherwise.

### Ethics approval

This study analyzed publicly available RNA-sequencing data and commercially available tissue microarrays. According to the Ethics Committee of the Medical Faculty, Martin Luther University Halle-Wittenberg, no additional approval was required. All animal experiments were approved by the competent authority (Landesverwaltungsamt Sachsen-Anhalt, approval no. K6IM17) and conducted in accordance with applicable national and institutional guidelines for animal welfare.

## Acknowledgements

The authors thank the Core Facility Imaging and the Core Unit NGS Analytics of the Medical Faculty, Martin Luther University Halle-Wittenberg, for providing equipment and technical support for imaging, flow cytometry and RNA-sequencing data processing.

## Author contributions

NB and AR performed the majority of experiments. NB conceived and coordinated the project and analyzed results. RBR, JU, BG, TS, ST, MD, and LMP contributed to individual experiments. MG and NB analyzed the RNA-seq data. NH managed the KPC mouse colony, prepared the animal experimentation protocol and contributed to organoid generation. WS, EG and JR provided resources. NB and SH wrote the research manuscript. All authors approved the final research manuscript. SH, WS, JR and NB provided research funding.

## Declaration of generative AI use

OpenAI’s ChatGPT was used to assist with manuscript drafting, language editing, and the development and refinement of R scripts for data analysis and visualization. All analyses, results, and scientific interpretations were critically reviewed and verified by the authors, who take full responsibility for the content of the manuscript.

## Data availability

RNA-sequencing data are deposited under accession GSE319148. Additional data supporting the findings of this study are available from the corresponding authors upon reasonable request.

## Supplementary information

Supplementary Tables: T1, HR interaction of canonical RBPs and CTLs; T2, GSEA of IGF2BP1-positive versus IGF2BP1-negative ductal type 2 cells; T3, GSEA following IGF2BP1 depletion in PANC-03.27 cells; T4, metadata of human patient samples used for spatial analyses; T5, materials.

